# LipidBoltz: fine-tuning a co-folding method for structure prediction of non-annular lipid–protein complexes

**DOI:** 10.64898/2026.12.05.771604

**Authors:** Li-Yen Yang, Yunan Luo, Andrew C. McShan

## Abstract

Lipids can bind to well-defined protein pockets to form non-annular lipid–protein complexes that regulate immune recognition, lipid transport, cell signaling, metabolism, and other biological processes. However, existing general-purpose docking and co-folding methods often struggle to accurately predict lipid binding poses while maintaining physical plausibility. To address this challenge, we introduce LipidBoltz, an open-source co-folding model that adapts Boltz-1 through fine-tuning on 1,839 curated experimental non-annular lipid–protein complexes, incorporating protein-based rigid alignment and an enhanced diffusion loss that emphasizes lipid coordinate accuracy and lipid–protein interfacial geometry. On a benchmark of 54 held-out lipid–protein complexes, LipidBoltz achieves higher mean lipid-pose success rates than pretrained Boltz-1 and AlphaFold 3 (60% versus 44% and 50% at a 3 Å RMSD threshold, respectively). LipidBoltz also achieves higher mean PoseBusters-valid success rates at a 3 Å RMSD threshold (54% versus 40% and 33%, respectively) while preserving high protein-structure prediction accuracy (LDDT 0.91, TM-score 0.96). These improvements extend to lipid–protein complexes with low similarity to the training data, although generalization to structurally distant complexes remains challenging. By improving the accuracy and physical plausibility of predicted lipid binding poses, LipidBoltz provides a foundation for investigating lipid–protein binding modes at the atomic level and generating experimentally testable hypotheses in lipid biology.

## 1. Introduction

Lipids are essential components of cellular systems that participate in far more than the formation of biological membranes. In contrast to the relatively nonspecific interactions between membrane proteins and surrounding annular lipids, many lipids form stable, non-annular complexes in well-defined protein pockets, with interactions mediated by a combination of hydrogen bonding and polar contacts involving lipid headgroups, together with hydrophobic and van der Waals interactions involving lipid acyl chains[1–7]. For example, CD1 antigen-presenting receptors bind diverse endogenous and exogenous lipids within a hydrophobic groove and present them to T cell receptors, directly linking non-annular lipid recognition to adaptive and innate immunity[8–10]. Cytochrome P450 fatty acid decarboxylases bind long-chain fatty acids within their catalytic pockets and catalyze their oxidative decarboxylation into terminal alkenes, highlighting the role of specific protein–lipid interactions in enzymatic catalysis[11–14]. The diverse biological functions of lipid–protein interactions, together with advances in structural biology, lipidomics, and computational methods, have motivated growing efforts to characterize lipid–protein recognition at the molecular level[15–19].

Elucidating the atomic-resolution structures of non-annular lipid–protein complexes is paramount to deciphering the molecular mechanisms underlying lipid biology and facilitating the rational, structure-guided design of novel therapeutics[15, 18]. However, experimental structure determination remains challenging, as lipids are often poorly soluble in aqueous buffers, bind proteins with modest affinity, modulate protein conformational heterogeneity, and can be difficult to resolve in density maps owing to their flexibility[20, 21]. Computational structure prediction, traditionally relied on molecular docking[22], offer a valuable complement. Recent advances, including deep-learning-based docking methods such as DiffDock and all-atom co-folding models such as AlphaFold 3, Chai-1, Boltz-1, and RoseTTAFold All-Atom, have expanded protein–ligand structure prediction capabilities[23–27]. However, these general-purpose models are not tailored to lipid–protein interactions, which present distinct challenges arising from lipid chemical diversity, conformational flexibility, and specialized binding modes[15]. Although molecular dynamics-based methods can identify and characterize lipid-binding sites in membrane proteins and non-annular lipid–protein complexes[28, 29], their application requires accurate initial structural models, specialized expertise, and substantial computational time.

Our group’s LiPP benchmark study revealed substantial limitations in existing general purpose methods for lipid-pose prediction, particularly for previously unseen complexes when physical validity was considered[30]. Among all methods evaluated, AlphaFold 3 achieved the strongest lipid-pose performance among the evaluated methods, highlighting the promising direction of co-folding approaches for lipid–protein structure prediction. Unlike conventional docking, co-folding models jointly predict protein and ligand coordinates, allowing protein conformations and ligand binding poses to be modeled simultaneously[31]. This capability may be particularly advantageous for lipid–protein complexes, where binding events can involve mutual structural adaptation. These findings motivated us to adapt pretrained co-folding models to better capture lipid-specific interactions to improve lipid–protein complex prediction. However, task-specific adaptation of some leading models is limited by the lack of publicly available training code, as in the case of AlphaFold 3 and Boltz-2, as well as restrictions on model-weight usage for AlphaFold 3. In contrast, Boltz-1, an open-source biomolecular co-folding model inspired by AlphaFold 3, provides both pretrained weights and training code, making it a practical foundation for task-specific fine-tuning[27]. Therefore, we selected Boltz-1 as the framework for our study.

Here, we present LipidBoltz, an open-source co-folding model developed by fine-tuning Boltz-1 to enhance structure prediction of non-annular lipid–protein complexes. The pretrained Boltz-1 model is fine-tuned using experimentally determined lipid–protein complex structures. We introduce lipid-focused training objectives to extend the accuracy of lipid placement while preserving protein structure prediction performance. We evaluate LipidBoltz against the pretrained Boltz-1 and AlphaFold 3 on 54 held-out experimental lipid–protein complexes where protein structure accuracy, lipid-pose accuracy, and physical validity are assessed. Our results demonstrate that lipid-specific fine-tuning improves lipid-pose prediction over pretrained Boltz-1 and improvements in physical and chemical validity of generated lipid-poses relative to AlphaFold 3. LipidBoltz also shows improvements on complexes with lower similarity to the training data. Together, these results establish LipidBoltz as an accessible, open-source computational tool for predicting non-annular lipid–protein complex structures, which will facilitate structure-based investigations of lipid–protein interactions.

## 2. Methods

### 2.1 Overview of LipidBoltz

We developed LipidBoltz, an all-atom co-folding model for non-annular lipid–protein complex structure prediction, by fine-tuning pretrained Boltz-1 on curated experimental lipid–protein complexes (Fig. 1). While Boltz-1 supports general biomolecular co-folding, its original training objective does not specifically prioritize lipid placement. Accordingly, we introduced a lipid-placement enhanced loss function emphasizing lipid coordinates and lipid–protein interactions. LipidBoltz builds upon the Boltz-1 architecture, comprising a representation-learning trunk and a diffusion-based structure module. During fine-tuning, the trunk learns lipid–protein representations, while the diffusion module generates all-atom complex structures. Both modules are jointly optimized using the proposed loss function to improve lipid–protein complex prediction.

**Fig. 1.**
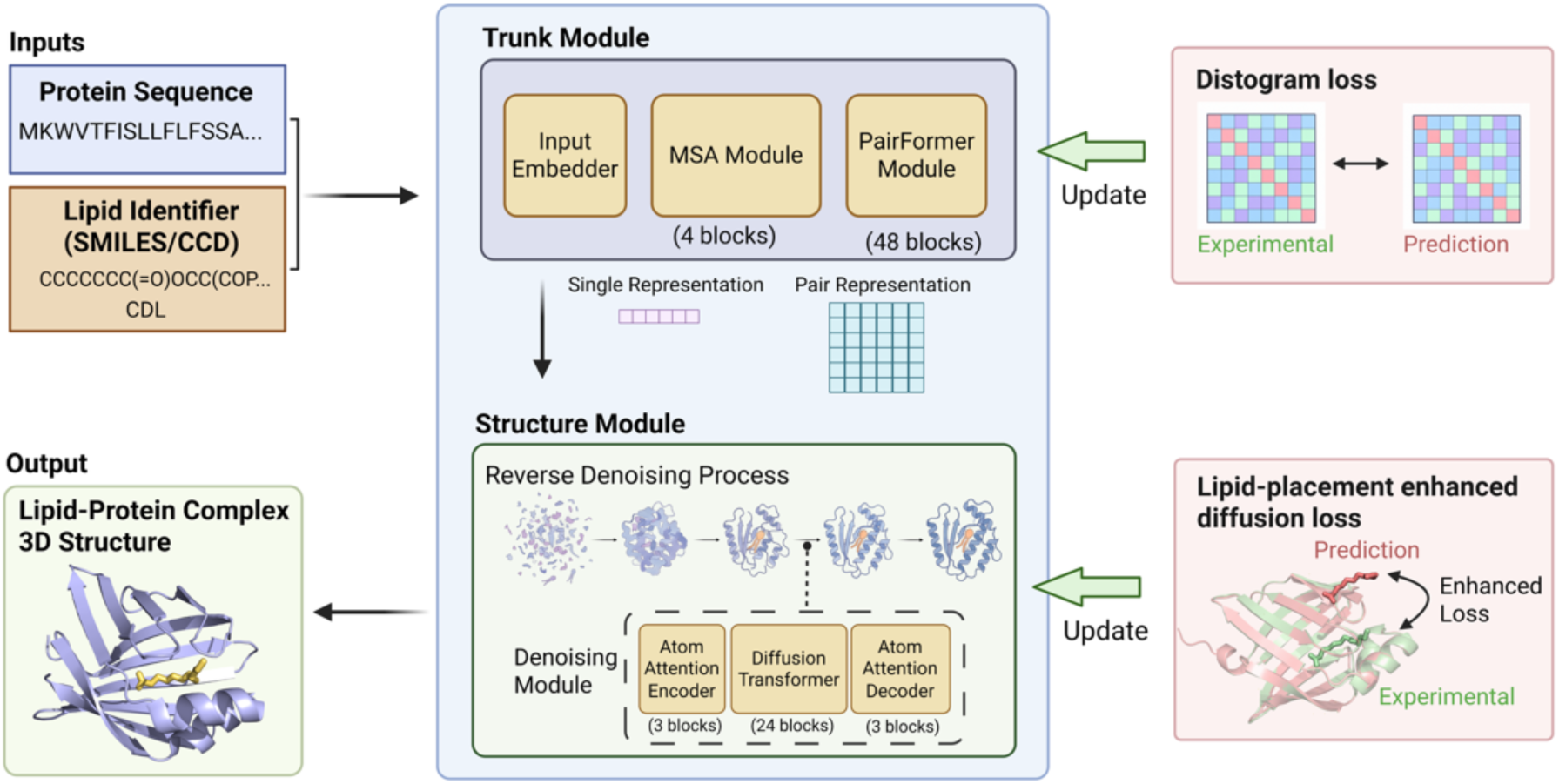
Overview of LipidBoltz framework. Protein amino acid sequence and lipid identity (specified by SMILES or CCD code) are provided as inputs to LipidBoltz. The trunk and diffusion-based structure modules are initialized with pretrained Boltz-1 weights, and both modules are updated during fine-tuning.

### 2.2 Dataset preparation and preprocessing

#### Dataset collection and quality filtering

To construct a dataset for fine-tuning Boltz-1 toward lipid–protein complex prediction, we collected experimentally determined lipid–protein structures from BioDolphin[19], comprising 127,359 pairs of 1:1 lipid–protein interactions derived from 14,891 Protein Data Bank (.pdb) files. To ensure structural quality and consistency, a series of filters were applied to the collected lipid–protein complexes. Structures containing unknown or modified protein residues were removed, as were complexes in which the lipid was covalently bonded to the protein. We further excluded structures with large discontinuities in the protein backbone, defined as Cα–Cα gaps greater than 10 Å between consecutive residues. Only structures with a reported experimental resolution better than 4 Å were retained. Finally, to ensure that the lipid represent a physically interacting binding partner rather than a distant co-resolved molecule, a complex is only included when the closest lipid–protein interatomic distance fall between 0.5 and 5 Å.

#### Redundancy reduction and dataset partitioning

We partitioned the dataset using September 30, 2021, as a temporal cutoff, consistent with the reported training-data cutoffs of Boltz-1 and AlphaFold 3. Structures released on or before this date formed the initial training dataset (Training Dataset A), comprising 19,583 annular and non-annular lipid–protein complexes. We also constructed a refined training dataset (Training Dataset B) that contains strictly 1,839 non-annular lipid–protein complexes. Although Training Dataset A included annular and non-annular lipid–protein interactions to increase the amount of training data, preliminary fine-tuning experiments yielded limited improvements even on the training set. We therefore restricted the training data to non-annular interactions (Training Dataset B) to reduce potential noise from less specific binding of annular lipids. Training Dataset B was used for all subsequent experiments reported in this study.

Structures released after the cutoff date were reserved for validation if they were not included in our independent held-out test dataset described in the next paragraph. To further reduce potential information leakage, protein sequences were clustered using DIAMOND[32] at 90% sequence identity, and lipid Tanimoto similarity was calculated using atom-pair fingerprints with RDKit[33]. Validation complexes were excluded if their proteins belonged to a protein cluster with their lipids having a Tanimoto similarity greater than 0.8 to any lipid associated with that cluster. The remaining validation complexes were manually screened to retain only non-annular lipid–protein interactions, which are the scope of the study, resulting in 82 lipid–protein complexes.

For held-out evaluation, we developed the LiPP2 test set, an expanded version of the original Lipid–Protein Poses (LiPP) benchmark test set[30]. The LiPP test set was established to provide a standardized evaluation of lipid–protein structure prediction methods, including molecular docking and biomolecular co-folding approaches. The original LiPP test set comprises 36 nonredundant, non-annular lipid–protein complexes obtained from the Protein Data Bank through the BioDolphin database, with structures released after September 30, 2021. To ensure structural quality, the benchmark was curated using stringent criteria, retaining only X-ray crystal structures with resolutions better than 2 Å and excluding complexes containing incomplete or chemically invalid lipids, stereochemical errors, steric clashes, or covalently bound lipids. We expanded this test set by incorporating additional structures released after the original LiPP test set was compiled, applying the same quality-control and redundancy-filtering criteria. The resulting LiPP2 test set comprises 54 lipid–protein complexes.

### 2.3 Training Procedure

#### Training Strategy

LipidBoltz was initialized from Boltz-1’s weights, with both the representation-learning trunk and diffusion-based structure module jointly fine-tuned on the curated lipid–protein training set. Training was performed on four NVIDIA H100 GPUs with an effective batch size of 64 using gradient accumulation. We adopted the Adam optimizer and AlphaFold 3-style learning-rate scheduler used in Boltz-1, with a base learning rate of 10^-5^ and a maximum learning rate of 6 ×10^-4^. The learning rate was warmed up over 20 steps and decayed by a factor of 0.99 every 100 steps beginning after step 100. Each training epoch sampled 512 complexes using Boltz’s cluster-based sampling strategy to reduce over-representation of highly similar complexes in each epoch. Training structures were cropped using the unified cropping algorithm in Boltz-1, which combines contiguous and spatial cropping, with limits of 512 tokens and 4,608 atoms per sample. Pocket conditioning was disabled during both training and validation to enable lipid pose prediction without predefined binding-site information. The model was trained with three recycling steps, 200 sampling steps, and a diffusion multiplicity of 16, while confidence prediction was disabled.

#### Lipid-placement enhanced loss function

The original Boltz-1 training objective combines diffusion-based structure prediction with auxiliary distogram and confidence prediction losses:

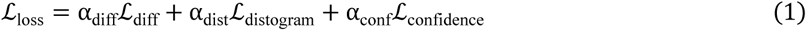

The diffusion loss (ℒ_diff_) supervises atomic coordinate generation, the distogram loss (ℒ*_distogram_*) trains pairwise distance predictions from the trunk representations, and the confidence loss (ℒ*_confidence_*) supervises estimates of predicted structural accuracy. *α*_diff_ , *α*_dist_ , and *α*_conf_ denote the weighting coefficients that control the relative contributions of the corresponding loss terms. During LipidBoltz fine-tuning, confidence prediction was disabled, and the original diffusion objective was replaced with a lipid-placement enhanced diffusion loss (ℒ_diff_enhanced_) which results in the total loss as follows:

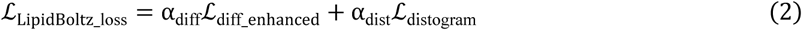

To emphasize lipid placement relative to the protein, we introduced a protein-based rigid alignment procedure for coordinate loss calculation. Specifically, the optimal rigid transformation was computed using the weighted Kabsch algorithm, as in the original Boltz-1 implementation, but with the alignment calculation restricted to only the resolved protein atoms rather than all resolved atoms before applying the transformation to all ground-truth atoms. By excluding lipid atoms from the alignment calculation, we prevent the rigid transformation from being influenced by lipid positioning errors, which could otherwise lead to an underestimation of lipid displacement relative to the protein. Following protein-based rigid alignment, ℒ*_diff_enhanced_* is calculated. We introduced two additional loss terms to the original Boltz’s diffusion loss ( ℒ*_diff_* = ℒ*_MSE_* + ℒ*_smoothLDDT_*) to strengthen the supervision of lipid placement and lipid–protein interactions:

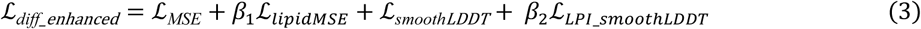

Here, evaluated using protein-aligned reference coordinates, ℒ_MSE_ denotes the original Boltz-1 weighted coordinate MSE loss, while ℒ*_lipidMSE_* introduces an additional coordinate error restricted to lipid atoms. Both coordinate losses retain the original Boltz-1 diffusion noise-level weighting factor (t̂ ² + σ²_data_) / (t̂ × σ_data_)². The ℒ_smoothLDDT_ term denotes the original global smooth-LDDT objective, whereas ℒ*_LPIsmoot_*_ℎ*L*DD*T*_ follows the same formulation but restricts the calculation to only lipid–protein atom pairs. The coefficients *β*_1_ and *β*_2_ control the relative contribution of each lipid specific objective to emphasize lipid coordinate accuracy and lipid–protein interatomic distance preservation, respectively. Details of the alignment procedure and loss functions are provided in section Supplementary A3.2.

#### Hyperparameters finetuning process

We explored several hyperparameter configurations to optimize LipidBoltz fine-tuning, including learning rates, effective batch size, and lipid-placement coefficients. Different parameter-freezing strategies were evaluated by selectively freezing different layers of the trunk and diffusion-based structure module. To mitigate overfitting, early stopping was applied based on the validation lipid-pose success rate, and the checkpoint achieving the highest validation performance was selected as the final model for evaluation. Detailed hyperparameter configurations and search settings are provided in Supplementary A1.Table S4.

#### Evaluation Protocol

We evaluated LipidBoltz on the LiPP2 benchmark test set and compared it against the pretrained Boltz-1[27] and AlphaFold 3[24]. AlphaFold 3 was included as a key reference because prior evaluation on the LiPP benchmark identified it as the strongest method for lipid–protein complex prediction among the tested general-purpose co-folding and docking approaches. For baseline evaluations, protein amino acid sequences and lipid CCD identifiers (Protein Data Bank Chemical Component Dictionary ID) were obtained from BioDolphin[19] and used as model inputs. To ensure a consistent inference setting across methods, all models were run with 200 diffusion sampling steps and 10 recycling iterations, with the random seed fixed to 10. For each complex, all methods generated 5 diffusion samples. For Boltz-1 and LipidBoltz, BOLTZ-STEERING was applied during interference. No additional structural refinement was applied. Detailed settings are provided in Supplementary A3.3.

Prediction quality was evaluated against experimental structures using OpenStructure[34] and PoseBusters[35], with metrics capturing both protein structural accuracy and lipid-placement quality: (a) Protein LDDT[36]: protein superposition-free local structural agreement calculated over heavy atoms, (b) Protein TM-score[37]: protein global structural similarity, (c) Protein RMSD: root-mean-square deviation (Cα-RMSD) following protein superposition, (d) Lipid RMSD: lipid-pose deviation of lipid heavy atoms after protein binding-site superposition, (e) Lipid-pose success rate: the fraction of predictions with lipid RMSD below thresholds of 2–4 Å, (f) PB-valid success rate: the fraction of predictions satisfying both the lipid RMSD threshold and PoseBusters validity criteria; and (g) LDDT-PLI[38]: the accuracy of protein–ligand interfacial geometry. For each complex, we reported both the mean value of each metric across all diffusion samples (mean) and the value from the best-performing diffusion sample for that metric (oracle).

## 3 Results and discussion

### LipidBoltz yields the strongest overall performance on LiPP2 benchmark test set

Previous evaluations of biomolecular co-folding models have shown that the protein component of lipid–protein complexes is generally predicted with high accuracy, whereas accurate lipid placement remains the primary challenge[30]. LipidBoltz is designed to improve lipid positioning and lipid–protein interaction geometry while preserving the protein-structure prediction capability inherited from Boltz-1. LipidBoltz consistently improves lipid-placement metrics relative to pretrained Boltz-1 and AlphaFold 3 across 54 lipid–protein complexes in the LiPP2 benchmark test set (Supplementary A1.Table S1 and Fig. 2). Lipid-pose success rates are higher across lipid RMSD thresholds of 2, 3, and 4 Å (Fig. 2A, left), and the cumulative success curves show that this advantage is maintained over a broad range of lipid RMSD thresholds rather than being restricted to a single cutoff (Fig. 2B, left). LipidBoltz also achieves the strongest observed LDDT-PLI performance among the evaluated methods (Supplementary A1.Table S1).

PB-validity indicates whether a predicted pose passes all PoseBusters checks for chemical validity, intramolecular geometry, and intermolecular interactions, including stereochemistry, bond geometry, and steric clashes[35]. PB-valid success rates complement lipid-pose success rates by assessing the physical plausibility of predicted structures additional to their ligand RMSD thresholds. The improvement of LipidBoltz is particularly evident when PB-valid success rates are considered. At the < 3 Å lipid RMSD threshold, the mean PB-valid success rate increases from 40.3% for pretrained Boltz-1 to 54.0% for LipidBoltz, compared with 33.3% for AlphaFold 3 (Supplementary A1.Table S1). LipidBoltz achieves the highest observed PB-valid success rates across the 2–4 Å thresholds (Fig. 2A, right), and this advantage is also reflected in the cumulative analysis, where its PB-valid success curve remains above those of the baseline models across most of the RMSD range (Fig. 2B, right). Performance stratified by lipid class shows that LipidBoltz improves over pretrained Boltz-1 for prenol lipids, fatty acyls, polyketides, and sterol lipids, while remaining comparable for glycerophospholipids (Fig. 2C). Relative to AlphaFold 3, LipidBoltz matches or exceeds performance for most classes, with the largest advantage observed for sterol lipids (Fig. 2C). Consistent with the success-rate analysis, LipidBoltz shows a mean lipid RMSD distribution shifted toward more accurate poses, with a lower median than pretrained Boltz-1 and AlphaFold 3 (Fig. 2D).

To evaluate the contribution of the proposed lipid-placement enhanced loss function, we further conducted an ablation study comparing LipidBoltz with Boltz-1 fine-tuned on the same training dataset using the original loss function. Compared with fine-tuning using the original loss, LipidBoltz significantly increased the mean lipid-pose success rate at 3 Å by 7.04 percentage points (53.70% to 60.74%; p = 0.030) and the mean PB-valid lipid-pose success rate by 5.55 percentage points (48.52% to 54.07%; p = 0.035). Additionally, mean lipid RMSD decreased by 0.40 Å (4.62 Å to 4.22 Å), while mean LDDT-PLI improved from 0.555 to 0.601 (Supplementary A1.Table S2). Together, these results demonstrate the benefit of the proposed lipid-placement enhanced loss function beyond fine-tuning alone.

**Fig. 2.**
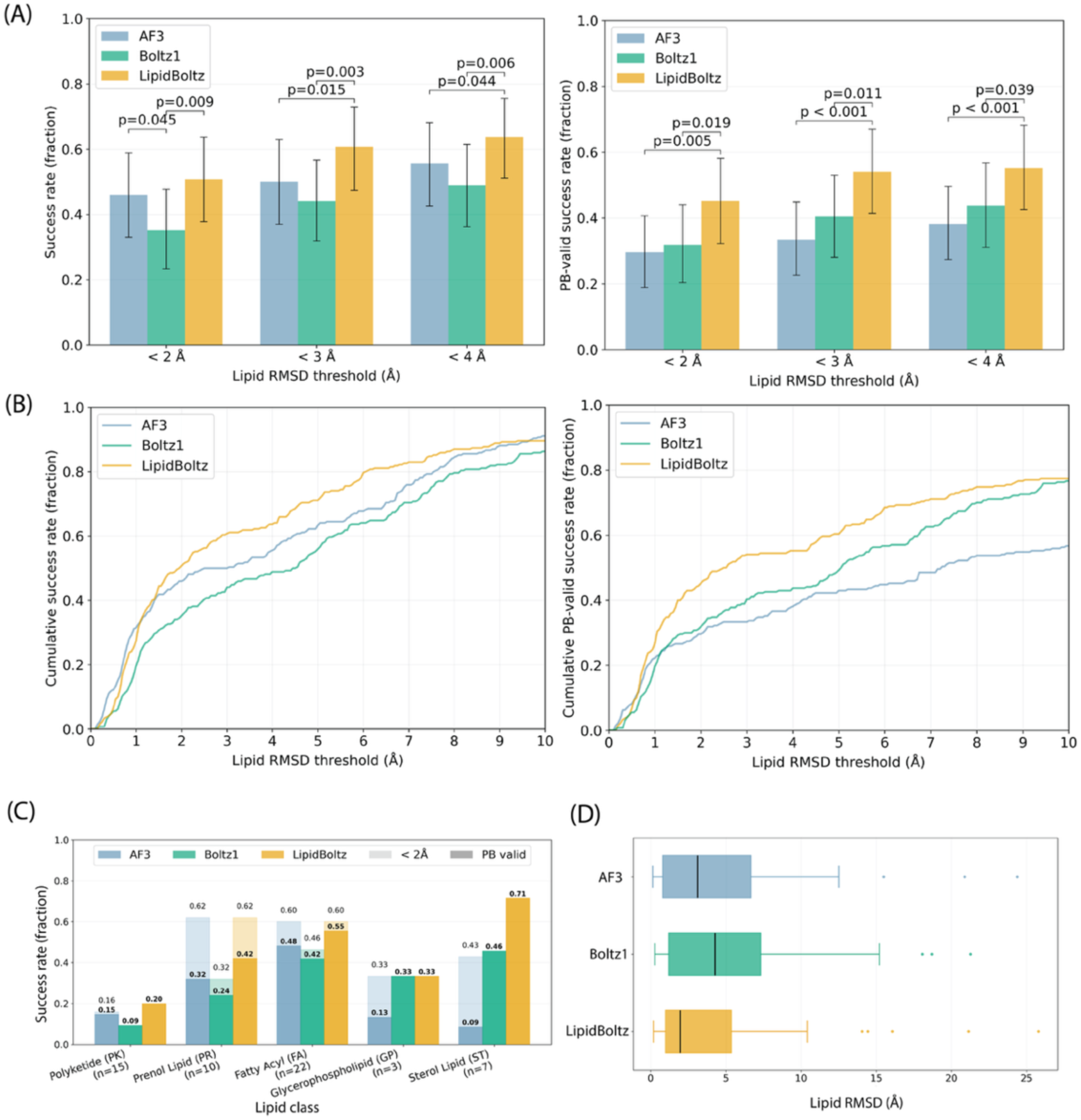
Comparative lipid-placement performance of AlphaFold 3, pretrained Boltz-1, and LipidBoltz on the LiPP2 benchmark test. For each target, metric values were averaged across all diffusion samples generated by each method before calculating the reported performance statistics. (A) Left: Lipid-pose success rates; right: PB-valid lipid-pose success rates, both at lipid RMSD thresholds of 2, 3, and 4 Å. Values in brackets indicate 95% percentile bootstrap confidence intervals based on 10,000 paired resamples with replacement across all three methods. P-values were calculated using two-sided paired permutation tests. (B) Cumulative success rates across lipid RMSD thresholds: Lipid-pose success rates (left). PB-valid lipid-pose success rates (right). (C) Lipid-pose success rates stratified by lipid class. (D) Distribution of mean lipid RMSD values across targets.

### Examination of overall physical validity

Beyond lipid-pose accuracy, we assessed the chemical and physical validity of all predicted poses across the LiPP2 benchmark using PoseBusters test suite[35], regardless of their lipid RMSD relative to the experimental structures (Fig. 3A and Supplementary A2.Fig. S1). All three methods achieved 100% chemical validity. Boltz-1 and LipidBoltz outperformed AlphaFold 3 in both intramolecular validity (93.6 % and 91.2% vs. 74.0%) and intermolecular validity (100% vs. 84.8%), highlighting the advantage of the Boltz-1 framework in promoting physically plausible predictions in lipid–protein complexes. Representative examples further illustrate the improvements in lipid placement and structural validity (Fig. 3B–E). For a luteolin/glutathione transferase complex, LipidBoltz accurately recovered the experimental lipid pose with an RMSD of 0.45 Å, compared with 4.03 Å for Boltz-1 and 7.20 Å for AlphaFold 3 (Fig. 3B). Additional statistics and examples revealed commonly observed validity violations in AlphaFold 3 predictions that were less frequent in Boltz-1 and LipidBoltz (Supplementary A2.Fig. S1), including minimum protein-ligand distance (Fig. 3C), double-bond stereochemistry (Fig. 3D), and tetrahedral chirality (Fig. 3E). Together, these results demonstrate that LipidBoltz combines the complementary strengths of improved lipid-pose accuracy and the favorable physical validity profile retained from the pretrained Boltz-1 framework.

**Fig. 3.**
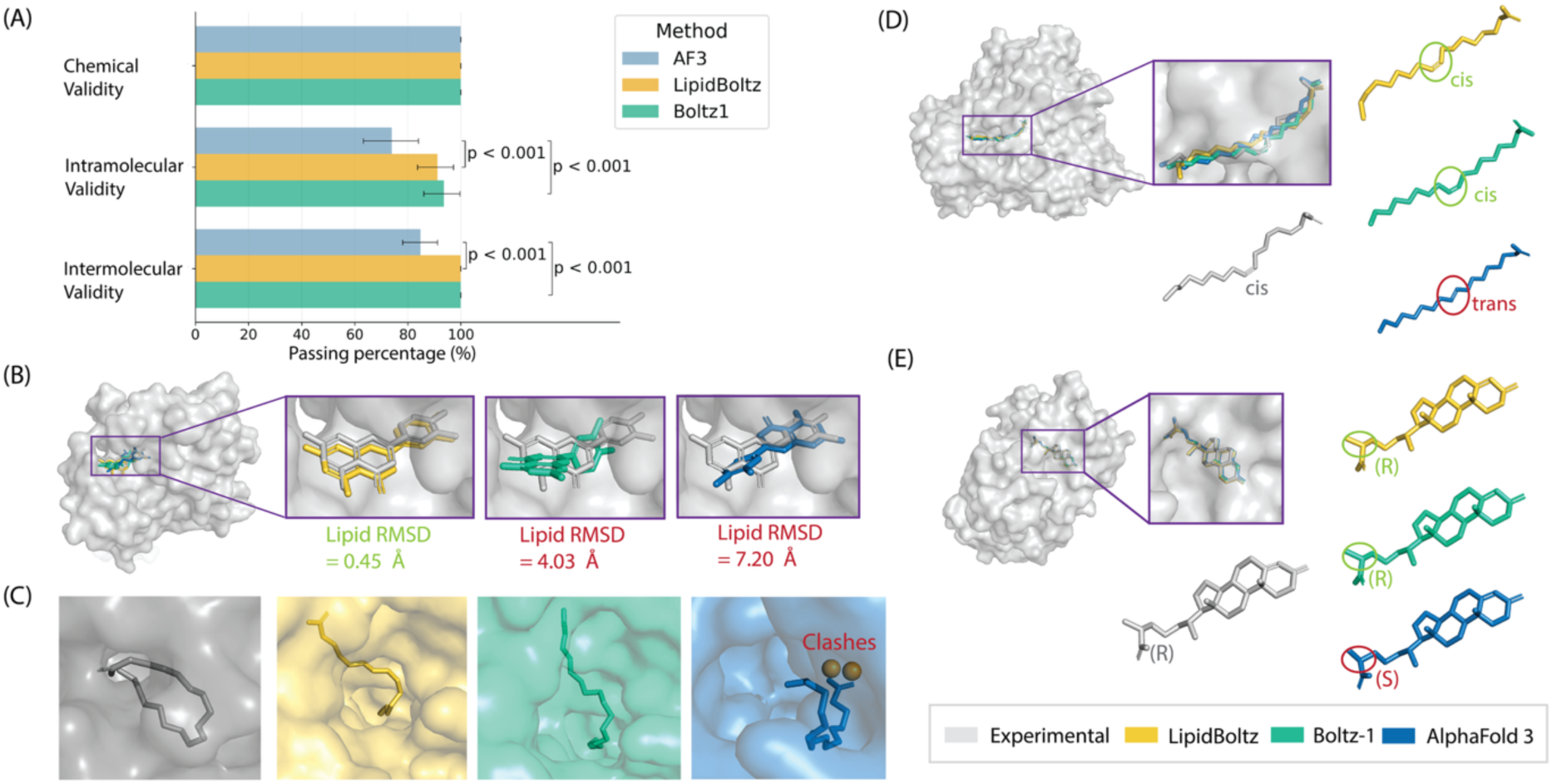
PoseBusters validity and representative predictions of AlphaFold 3, pretrained Boltz-1, and LipidBoltz. (A) Mean passing percentages of chemical, intramolecular, and intermolecular validity checks, calculated by averaging across diffusion samples for each target and then across all targets. (B–E) Representative lipid–protein complexes, with experimental structures shown in gray, LipidBoltz predictions in yellow, Boltz-1 predictions in cyan, and AlphaFold 3 predictions in blue. (B) Improved lipid-pose accuracy with LipidBoltz for a glutathione transferase/luteolin complex[39] (BioDolphin ID: BD7ebv-D-D-LU21). (C–E) Representative PoseBusters violations in AlphaFold 3 predictions: (C) protein–ligand steric clash in a lipoprotein carrier protein/stearic acid complex[40] (BioDolphin ID: BD8t5t-A-A-STE1). (D) incorrect double-bond stereochemistry (trans instead of cis) in an oleic acid complexed with a fatty acid decarboxylase[12] (BioDolphin ID: BD8w1k-A-A-OLA1), and (E) incorrect tetrahedral chirality (S instead of R) of 3-oxo-4-cholestenoic acid complexed with a nuclear receptor domain-containing protein[41] (BioDolphin ID: BD9tlx-C-C-DL41).

### LipidBoltz preserves protein-folding accuracy after lipid-specific fine-tuning

Since LipidBoltz was fine-tuned to place greater emphasis on lipid placement and lipid–protein interactions, we asked if its protein structure prediction accuracy remains comparable to the pretrained Boltz-1 model and AlphaFold 3. Consistent with our previous study[30], co-folding methods generally predict protein monomers in lipid–protein complexes with high accuracy, as also observed for AlphaFold 3 and Boltz-1 in this study (Fig. 4 and Supplementary A1.Table S3). LipidBoltz preserved protein structure prediction accuracy, with LDDT and TM-score distributions concentrated at high values and comparable to those of AlphaFold 3 and Boltz-1 across the LiPP2 benchmark test set (Fig. 4A,B). Averaged across all mean predictions in LiPP2 benchmark test set, LipidBoltz improved upon pretrained Boltz-1 and achieved performance comparable to AlphaFold 3 across all protein-structure metrics: Specifically, LipidBoltz achieved an LDDT of 0.9092, TM-score of 0.9614, and protein RMSD of 1.7078 Å, compared with 0.9050, 0.9533, and 1.9006 Å for Boltz-1, and 0.9113, 0.9601, and 1.8786 Å for AlphaFold 3, respectively (Supplementary A1.Table S3). These results indicate that the lipid-specific fine-tuning does not induce measurable degradation of the protein-folding capability inherited from Boltz-1. Instead, LipidBoltz preserves strong protein-structure accuracy of the pretrained model while redirecting optimization toward the more challenging task of lipid placement.

**Fig. 4.**
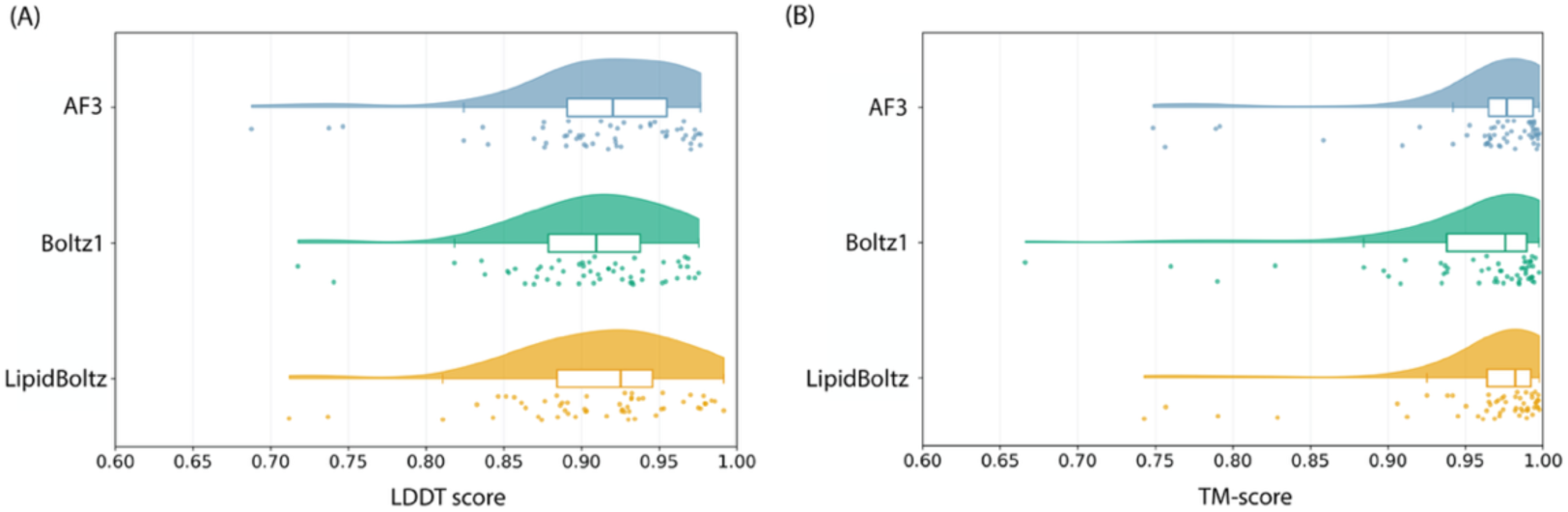
Raincloud plots of protein-structure accuracy across AlphaFold 3, pretrained Boltz-1, and LipidBoltz on LiPP2. Protein-structure accuracy metrics were calculated relative to the corresponding experimental structures and averaged across diffusion samples for each target. (A) Distribution of mean protein LDDT scores. (B) Distribution of mean protein TM-scores.

### Lipid-specific fine-tuning improves performance across similarity regimes

To assess whether the improvements from fine-tuning were limited to held-out test complexes resembling the training data, we stratified the LiPP2 benchmark according to complex similarity to the fine-tuning training set. The LiPP2 test complexes were divided into higher- and lower-similarity subsets based on a complex similarity score derived from independently assessing protein and lipid similarities to the training set (complex similarity ≥ 0.7 and < 0.7, respectively; defined in Supplementary A3.1). All evaluated co-folding methods exhibited reduced performance in the lower-similarity subset, highlighting the challenge of generalizing to lipid–protein complexes that are structurally distinct from those in the training data (Fig. 5A). Nevertheless, LipidBoltz improved the pretrained Boltz-1 across both similarity regimes with a shift toward lower mean lipid RMSD values (Fig. 5A). Similarly, LipidBoltz achieved higher lipid-pose success rates across both subsets (Fig. 5B). At the 4 Å RMSD threshold, LipidBoltz achieved a success rate of 37% in the lower-similarity subset, compared with 30% for both Boltz-1 and AlphaFold 3. In the higher-similarity subset, LipidBoltz reached a success rate of 85%, compared with 67% for Boltz-1 and 78% for AlphaFold 3. Importantly, the persistence of improvement in the lower-similarity subset indicates that lipid-specific fine-tuning extend beyond complexes closely resembling the training data. However, the substantially worse performance of all methods on the lower-similarity subset highlights the remaining difficulty of generalizing to more distant lipid–protein interactions.

**Fig. 5.**
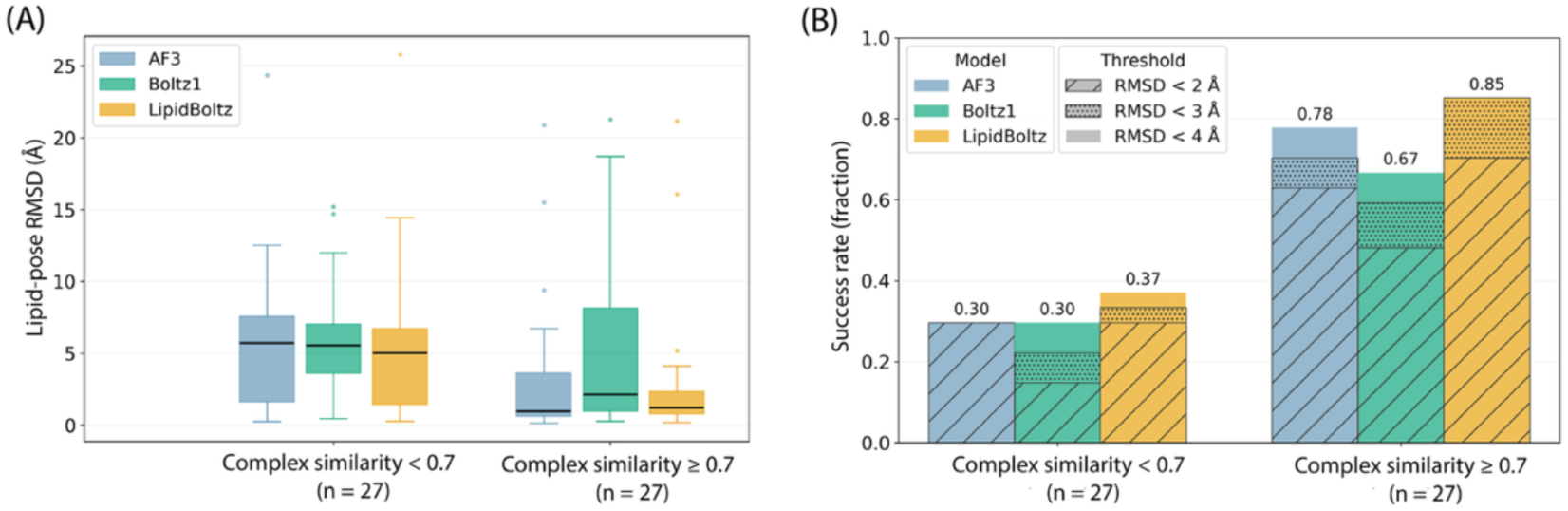
Lipid-pose prediction performance across training-set similarity regimes on the LiPP2 test benchmark. For each target, metric values were averaged across diffusion samples generated by each method. Performance across the two similarity subsets: (A) Distribution of mean lipid-pose RMSD in the two similarity subsets. (B) Lipid-pose success rates at lipid RMSD thresholds of 2, 3, and 4 Å.

## 4 Conclusion

We present LipidBoltz, an open-source lipid–protein co-folding model developed by fine-tuning Boltz-1 for non-annular lipid–protein complex structure prediction. To improve lipid placement accuracy, we fine-tuned Boltz-1 on curated lipid–protein complexes using an enhanced loss function emphasizing lipid coordinates and lipid–protein interactions. Our results on the LiPP2 benchmark demonstrate that LipidBoltz consistently improves lipid-pose prediction over pretrained Boltz-1 and achieves the highest overall lipid-placement performance among the evaluated methods, surpassing AlphaFold 3, previously identified as the best-performing method for lipid–protein complex prediction. LipidBoltz demonstrates improved lipid-pose accuracy across different lipid classes and both higher- and lower-similarity subsets, suggesting that the benefits of lipid-specific fine-tuning extend beyond complexes closely resembling the training data. Several limitations remain. Due to computational constraints, the confidence module to generate pTM, ipTM, pLDDT, and other metrics was not trained, preventing confidence-based assessment and ranking of predictions. Additionally, the size of the LiPP2 test benchmark was restricted by the limited availability of recently released, high-quality experimental lipid–protein complex structures, potentially limiting the generalizability of the results to a broader range of lipid–protein complexes. Despite these limitations and the remaining challenges in predicting more dissimilar complexes, LipidBoltz, as the first specialized co-folding model for lipid–protein complex structure prediction, demonstrates the value of adapting general-purpose co-folding models for specialized interactions and provides a foundation for advancing computational studies of non-annular lipid–protein interactions in the growing field of lipid biology.

## 5 Data Availability

The source code and data for LipidBoltz is publicly available at: https://github.com/mcshanlab/LipidBoltz

## Supplementary Information

### A1. Tables

**Table S1.** Lipid-placement performance of AlphaFold 3, pretrained Boltz-1, and LipidBoltz on the LiPP2 benchmark test set. Bold values indicate the best observed performance among the evaluated methods for each metric. Values in brackets indicate 95% percentile bootstrap confidence intervals based on 10,000 paired resamples with replacement across all three methods. Arrows indicate the preferred direction of performance (↑ higher is better; ↓ lower is better).

|  | **AlphaFold 3** | **Boltz-1** | **LipidBoltz** |
|---|---|---|---|
| Lipid Success Rate (< 2 Å) Oracle (↑) | 0.5000 [0.3704, 0.6296] | 0.4444 [0.3148, 0.5741] | **0.5370** [0.4074, 0.6667] |
| Lipid Success Rate (< 2 Å) Mean (↑) | 0.4593 [0.3296, 0.5889] | 0.3519 [0.2333, 0.4778] | **0.5074** [0.3778, 0.6370] |
| Lipid Success Rate (< 3 Å) Oracle (↑) | 0.5185 [0.3889, 0.6481] | 0.5000 [0.3704, 0.6296] | **0.6296** [0.5000, 0.7593] |
| Lipid Success Rate (< 3 Å) Mean (↑) | 0.5000 [0.3704, 0.6296] | 0.4407 [0.3185, 0.5667] | **0.6074** [0.4741, 0.7296] |
| Lipid Success Rate (< 4 Å) Oracle (↑) | 0.6111 [0.4815, 0.7407] | 0.5370 [0.4074, 0.6667] | **0.6667** [0.5370, 0.7963] |
| Lipid Success Rate (< 4 Å) Mean (↑) | 0.5556 [0.4259, 0.6815] | 0.4889 [0.3630, 0.6148] | **0.6370** [0.5111, 0.7556] |
| LDDT-PLI Oracle (↑) | 0.5969 [0.5099, 0.6836] | 0.5276 [0.4436, 0.6125] | **0.6308** [0.5481, 0.7102] |
| LDDT-PLI Mean (↑) | 0.5588 [0.4697, 0.6470] | 0.4822 [0.3996, 0.5662] | **0.6010** [0.5149, 0.6828] |
| Lipid PB-valid Success Rate (< 2 Å) Oracle (↑) | 0.3519 [0.2222, 0.4815] | 0.4074 [0.2778, 0.5370] | **0.4815** [0.3519, 0.6111] |
| Lipid PB-valid Success Rate (< 2 Å) Mean (↑) | 0.2963 [0.1889, 0.4074] | 0.3185 [0.2074, 0.4407] | **0.4519** [0.3222, 0.5815] |
| Lipid PB-valid Success Rate (< 3 Å) Oracle (↑) | 0.3704 [0.2407, 0.5000] | 0.4630 [0.3333, 0.5926] | **0.5741** [0.4444, 0.7037] |
| Lipid PB-valid Success Rate (< 3 Å) Mean (↑) | 0.3333 [0.2259, 0.4481] | 0.4037 [0.2815, 0.5296] | **0.5407** [0.4148, 0.6704] |
| Lipid PB-valid Success Rate (< 4 Å) Oracle (↑) | 0.4630 [0.3333, 0.5926] | 0.4815 [0.3519, 0.6111] | **0.5926** [0.4630, 0.7222] |
| Lipid PB-valid Success Rate (< 4 Å) Mean (↑) | 0.3815 [0.2741, 0.4963] | 0.4370 [0.3111, 0.5667] | **0.5519** [0.4259, 0.6815] |
| Lipid RMSD (Å) Oracle (↓) | 3.7966 [2.7732, 4.8888] | 4.8661 [3.6122, 6.2590] | **3.7193** [2.5160, 5.1160] |
| Lipid RMSD (Å) Mean (↓) | 4.6109 [3.3380, 6.0259] | 5.5015 [4.1988, 6.9107] | **4.2207** [2.9492, 5.7052] |

**Table S2.** Ablation study of the proposed lipid-placement enhanced loss function on the LiPP2 benchmark test set. Comparison of pretrained Boltz-1, Boltz-1 fine-tuned using the original Boltz-1 loss function, and LipidBoltz fine-tuned using the proposed lipid-placement enhanced loss function. Both fine-tuned models were trained on the same lipid–protein dataset under identical training settings, differing only in the loss function. Bold values indicate the best observed performance among the evaluated methods for each metric. Values in brackets indicate 95% percentile bootstrap confidence intervals based on 10,000 paired resamples with replacement across all three methods. Arrows indicate the preferred direction of performance (↑ higher is better; ↓ lower is better).

|  | **Boltz-1** | **Boltz-1 finetuned with its original loss** | **LipidBoltz** |
|---|---|---|---|
| Lipid Success Rate (< 2 Å) Oracle (↑) | 0.4444 [0.3148, 0.5741] | 0.4630 [0.3333, 0.5926] | **0.5370** [0.4074, 0.6667] |
| Lipid Success Rate (< 2 Å) Mean (↑) | 0.3519 [0.2333, 0.4778] | 0.4444 [0.3148, 0.5778] | **0.5074** [0.3778, 0.6370] |
| Lipid Success Rate (< 3 Å) Oracle (↑) | 0.5000 [0.3704, 0.6296] | 0.5741 [0.4444, 0.7037] | **0.6296** [0.5000, 0.7593] |
| Lipid Success Rate (< 3 Å) Mean (↑) | 0.4407 [0.3185, 0.5667] | 0.5370 [0.4074, 0.6667] | **0.6074** [0.4741, 0.7296] |
| Lipid Success Rate (< 4 Å) Oracle (↑) | 0.5370 [0.4074, 0.6667] | 0.6111 [0.4815, 0.7407] | **0.6667** [0.5370, 0.7963] |
| Lipid Success Rate (< 4 Å) Mean (↑) | 0.4889 [0.3630, 0.6148] | 0.6000 [0.4704, 0.7259] | **0.6370** [0.5111, 0.7556] |
| LDDT-PLI Oracle (↑) | 0.5276 [0.4436, 0.6125] | 0.5846 [0.5002, 0.6690] | **0.6308** [0.5481, 0.7102] |
| LDDT-PLI Mean (↑) | 0.4822 [0.3996, 0.5662] | 0.5552 [0.4703, 0.6385] | **0.6010** [0.5149, 0.6828] |
| Lipid PB-valid Success Rate (< 2 Å) Oracle (↑) | 0.4074 [0.2778, 0.5370] | 0.4259 [0.2963, 0.5556] | **0.4815** [0.3519, 0.6111] |
| Lipid PB-valid Success Rate (< 2 Å) Mean (↑) | 0.3185 [0.2074, 0.4407] | 0.4000 [0.2778, 0.5296] | **0.4519** [0.3222, 0.5815] |
| Lipid PB-valid Success Rate (< 3 Å) Oracle (↑) | 0.4630 [0.3333, 0.5926] | 0.5185 [0.3889, 0.6481] | **0.5741** [0.4444, 0.7037] |
| Lipid PB-valid Success Rate (< 3 Å) Mean (↑) | 0.4037 [0.2815, 0.5296] | 0.4852 [0.3556, 0.6148] | **0.5407** [0.4148, 0.6704] |
| Lipid PB-valid Success Rate (< 4 Å) Oracle (↑) | 0.4815 [0.3519, 0.6111] | 0.5185 [0.3889, 0.6481] | **0.5926** [0.4630, 0.7222] |
| Lipid PB-valid Success Rate (< 4 Å) Mean (↑) | 0.4370 [0.3111, 0.5667] | 0.5000 [0.3704, 0.6296] | **0.5519** [0.4259, 0.6815] |
| Lipid RMSD (Å) Oracle (↓) | 4.8661 [3.6122, 6.2590] | 4.3342 [3.0607, 5.7453] | **3.7193** [2.5160, 5.1160] |
| Lipid RMSD (Å) Mean (↓) | 5.5015 [4.1988, 6.9107] | 4.6218 [3.3622, 6.0763] | **4.2207** [2.9492, 5.7052] |

**Table S3.** Protein-structure prediction performance of AlphaFold 3, pretrained Boltz-1, and LipidBoltz on the LiPP2 benchmark test set. Bold values indicate the best observed performance among the evaluated methods for each metric. Values in brackets indicate 95% percentile bootstrap confidence intervals based on 10,000 paired resamples with replacement across all three methods. Arrows indicate the preferred direction of performance (↑ higher is better; ↓ lower is better).

|  | **AlphaFold 3** | **Boltz-1** | **LipidBoltz** |
|---|---|---|---|
| Protein LDDT Oracle (↑) | **0.9206** [0.9060, 0.9336] | 0.9107 [0.8961, 0.9237] | 0.9147 [0.8995, 0.9283] |
| Protein LDDT Mean (↑) | **0.9113** [0.8948, 0.9263] | 0.9050 [0.8906, 0.9183] | 0.9092 [0.8937, 0.9239] |
| Protein TM Oracle (↑) | **0.9691** [0.9552, 0.9803] | 0.9584 [0.9409, 0.9728] | 0.9679 [0.9540, 0.9791] |
| Protein TM Mean (↑) | 0.9601 [0.9433, 0.9746] | 0.9533 [0.9350, 0.9687] | **0.9614** [0.9450, 0.9753] |
| Protein RMSD (Å) Oracle (↓) | **1.4775** [1.0334, 2.0661] | 1.6674 [1.1841, 2.2745] | 1.4818 [1.0238, 2.0980] |
| Protein RMSD (Å) Mean (↓) | 1.8786 [1.2539, 2.6323] | 1.9006 [1.3638, 2.5661] | **1.7078** [1.1858, 2.3690] |

**Table S4.** Hyperparameter configurations and trainable layers searched during LipidBoltz fine-tuning. The table summarizes the hyperparameter values and model-freezing strategies explored during training. Values in bold indicate the configurations selected for the final LipidBoltz model based on validation performance.

| **Hyperparameter** | **Search Space** |
|---|---|
| Maximum learning rates (max_lr) | 3x10<sup>-6</sup>, 10<sup>-5</sup>, 3x10<sup>-5</sup>, 3x10<sup>-4</sup>, **6x10<sup>-4</sup>,** 10<sup>-3</sup>, 1.2x10<sup>-3</sup>, 2.4x10<sup>-3</sup> |
| Base learning rates (base_lr) | 0, 10<sup>-3</sup>, **10<sup>-5</sup>** |
| Learning rate decay start step (lr_start_decay_after_n_steps) | **100**, 1000 |
| Learning rate decay intervals (lr_decay_every_n_steps) | **20**, 100 |
| Learning rate decay factor (lr_decay_factor) | 0.8, 0.95, **0.99** |
| Effective batch size | 16, 32, **64**, 128 |
| Lipid placement coefficient β<sub>1</sub> | 0, **0.1**, 1 |
| Lipid placement coefficient β<sub>2</sub> | 0, 0.1, **0.3**, 1 |
| Trainable model components | Structure module (atom attention decoder) only,<br>Structure module (atom attention decoder + final 2 token transformer blocks) only,<br>Structure module (atom attention decoder + final 4 token transformer blocks) only,<br>Full structure module,<br>Trunk module (final pairformer block) + Full structure module,<br>Trunk module (final 24 Pairformer blocks) + Full structure module,<br>**Full Trunk Module + Full Structure Module** |

### A2. Figures

**Fig. S1.**
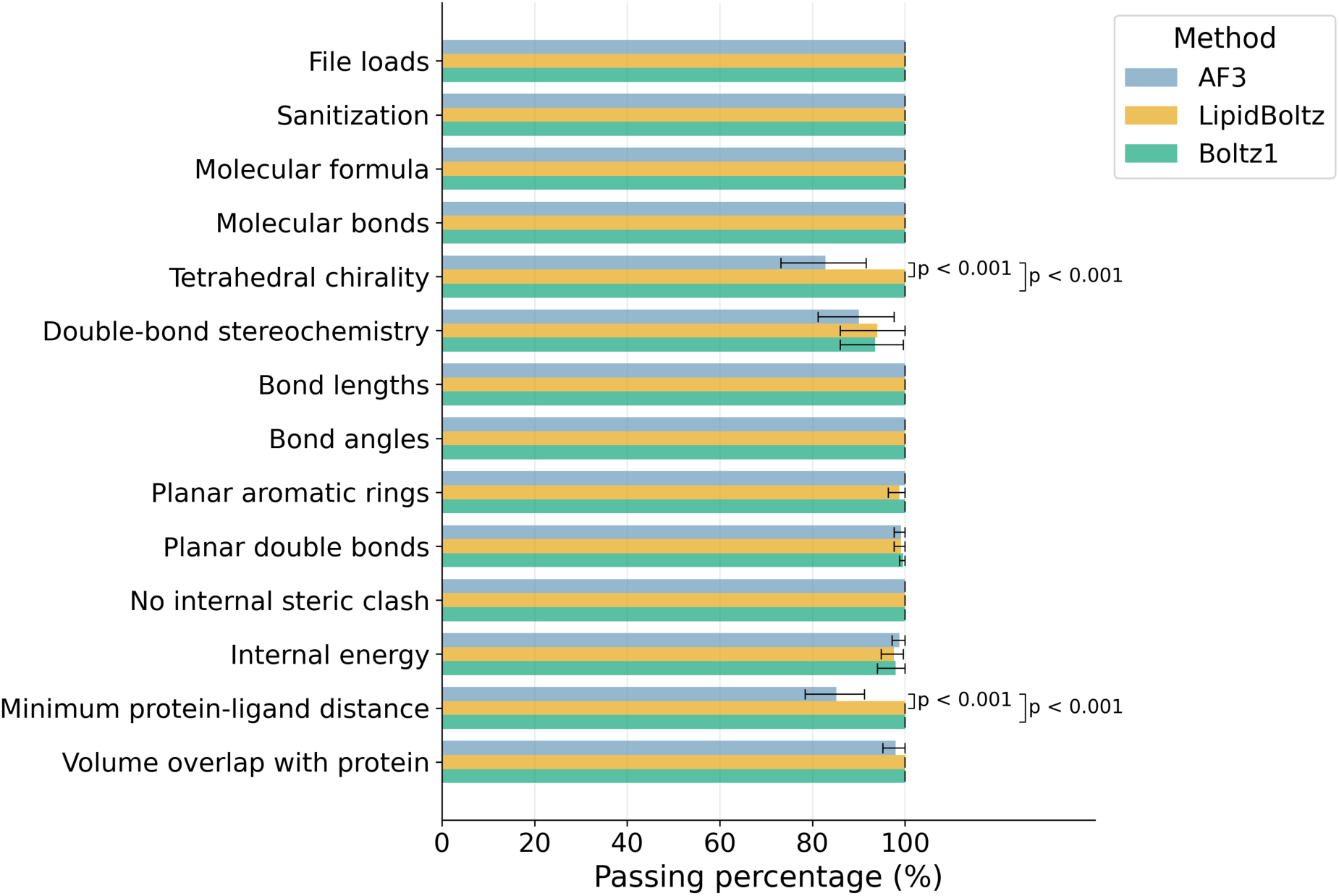
Details of percentages of mean predictions passing each PoseBusters test categories. PoseBusters tests were grouped as in Fig. 3A into three categories: (1) chemical validity: file loading, sanitization, molecular formula, and bond correctness, (2) intramolecular validity: double bond stereochemistry, tetrahedral chirality, bond lengths, bond angles, internal steric clashes, planarity of double bonds, and energy ratio tests, and (3) intermolecular validity: minimum protein–ligand distance and volume overlap with the protein. Values in brackets indicate 95% percentile bootstrap confidence intervals based on 10,000 paired resamples with replacement across all three methods. P-values were calculated using two-sided paired permutation tests.

### A3. Additional Notes

#### A3.1 Complex Similarity

For each test complex, we independently quantified the similarity of its protein and lipid components to the training set. The best matching lipid Tanimoto score (lipid similarity) was defined as the maximum Tanimoto similarity found between the specific test set lipid and all training set lipids, calculated using 2,048-bit RDKit[33] atom-pair fingerprints. The best matching protein identity (protein similarity) was defined as the fractional sequence identity (fident) between each test protein and its best-matching training protein, identified by the lowest E-value calculated with MMseqs2[42].

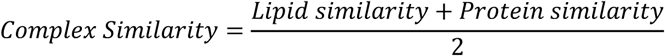

#### A3.2 Lipid-placement enhanced loss Protein-based rigid alignment

We used the weighted rigid-alignment implementation from Boltz-1, based on Algorithm 28 of the AlphaFold 3 supplementary methods, but replaced the standard all-atom alignment weights with protein-only weights:

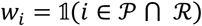

where *P* and ℛ denote the sets of protein atoms and experimentally resolved atoms, respectively. These weights ensure that only resolved protein atoms contribute to the calculation of the ground-truth and predicted coordinate centroids, as well as the optimal rotation and translation of the ground truth structure in the Kabsch algorithm. The resulting transformation was subsequently applied to all ground-truth atoms, including lipid atoms. This approach preserves lipid placement errors relative to the protein by preventing lipid coordinates from influencing the alignment.

#### Lipid-specific coordinate MSE loss

Following protein-based rigid alignment, we introduced an additional coordinate mean squared error (MSE) loss restricted to resolved lipid atoms:

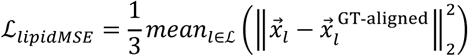

Where ℒ denotes the set of lipid atoms, 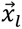 and 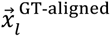 represent the predicted and aligned ground-truth coordinates, respectively. This term follows the original Boltz-1 coordinate MSE formulation, including its diffusion noise-dependent weighting, but calculates the error exclusively over lipid atoms. The additional loss increases the contribution of lipid positioning errors during fine-tuning.

#### Lipid–protein interface smooth-LDDT loss

We further introduced a lipid–protein interface smooth-LDDT loss based on the original Boltz-1 smooth-LDDT formulation (based on AlphaFold 3 Algorithm 27), with the pairwise distance calculation restricted to lipid–protein atom pairs. Specifically, a pair mask 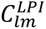 was added (AlphaFold 3 Algorithm 27: after equation 6 and prior to equation 7):

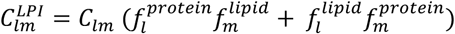

where *C_lm_* is the original distance-based inclusion mask from AlphaFold 3, and 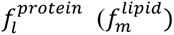 and 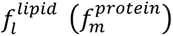 are binary indicators specifying whether atom *l* (or *m*) belongs to the protein or lipid, respectively. This mask retains only lipid–protein atom pairs that satisfy the original distance cutoff, providing additional supervision of interatomic distance accuracy across the lipid–protein interface.

#### A3.3 MSA settings

For Boltz-1 and LipidBoltz, `uniref30_2302` and `colabfold_envdb_202108` were used to generate MSAs following Boltz-1’s default set up from MMseqs2/ColabFold MSA server pipeline. For AlphaFold 3, MSAs were generated using the default JackHMMER-based pipeline with UniRef90 (`uniref90_2022_05`), MGnify (`mgy_clusters_2022_05`), and Small BFD for unpaired MSAs, and UniProt (`uniprot_all_2021_04`) for paired MSAs.

## A4. Acknowledgements

A.C.M. acknowledges funding from the National Science Foundation through CAREER Award #2442018. Y.L. acknowledges funding from the National Institute of General Medical Sciences of the National Institutes of Health under the award R35GM150890. This research was supported in part through research cyberinfrastructure resources and services provided by the Partnership for an Advanced Computing Environment (PACE) at the Georgia Institute of Technology, Atlanta, Georgia, USA. This work used allocations from the Advanced Cyberinfrastructure Coordination Ecosystem: Services & Support (ACCESS) program, which is supported by U.S. National Science Foundation grants #2138259, #2138286, #2138307, #2137603, and #2138296.

